# Label-free longitudinal population morphology profiling of drug response in 3D cancer models

**DOI:** 10.64898/2026.12.02.770942

**Authors:** Silpa Chandrabhasi Sindhu, Angelo Audish, Priyanka Rana, Xingnan Li, Helen Rizos, Sidong Liu

**Author notes:** Helen Rizos and Sidong Liu are co-senior authors.

## Abstract

**Motivation:** Three-dimensional (3D) cancer models provide physiologically relevant systems for studying treatment response, but destructive endpoint assays provide limited information about how phenotypic responses evolve over time. Label-free brightfield (BF) microscopy enables repeated imaging of the same cultures, yet quantifying treatment-associated morphological heterogeneity at the population level remains challenging.

**Results:** We developed a longitudinal population morphology-profiling framework from 3D BF imaging. Object-level measurements were represented using 22 interpretable features and encoded using a shared morphological Bag-of-Words representation, with each treatment condition represented by its distribution across recurring morphology states. Treatment-associated redistribution was quantified using baseline-corrected matched-control Jensen-Shannon distance. Across four cancer model datasets, morphology-state distributions changed in dose- and model-dependent patterns. At 96 h, the morphology response was strongly associated with independent CellTiter-Glo 3D treatment effect across 20 treated dataset-dose conditions (Spearman *ρ* = 0.874, Pearson *r* = 0.703, within-dataset permutation *p* = 0.0004). The association remained stable under leave-one-dataset-out (*ρ* = 0.839 *−* 0.914), leave-one-dose-position-out (*ρ* = 0.826 *−* 0.909), and leave-one-condition-out (*ρ* = 0.853 *−* 0.925) analyses. Sensitivity analyses further showed that the principal association was retained across alternative feature representations and preprocessing configurations. These findings support longitudinal 3D BF morphology profiling as a complementary, non-destructive phenotypic view of drug response.

**Availability and implementation:** Source code, documentation, and example data are publicly available through the project GitHub repository and archived on Zenodo at https://doi.org/10.5281/zenodo.23949141

**Supplementary information:** Supplementary data are available with the manuscript.

## 1. Introduction

Three-dimensional (3D) cancer models, including spheroids, organoids, and bioprinted constructs, are increasingly used for drug-response studies because they recapitulate important features of tumour biology that are incompletely represented in conventional two-dimensional (2D) monolayer cultures. These features including cell-cell interactions, extracellular-matrix organisation, spatial heterogeneity, nutrient and oxygen gradients, and treatment-associated phenotypic changes (Edmondson et al., 2014), (Manduca et al., 2023). Consequently, 3D models offer a more physiologically relevant platform for functional drug-response studies, where therapeutic effects may be reflected not only in changes in viable cellular burden, but also by changes in morphology, tissue organisation, and cellular population composition over time. In functional precision oncology, direct drug testing in living tumour models can provide phenotypic evidence of treatment sensitivity or resistance (Letai et al., 2022).

Quantitative assessment of treatment response in 3D cultures commonly relies on endpoint biochemical assays. ATP-based assays such as CellTiter-Glo (CTG) 3D provide an established measure of metabolically active viable cellular burden in 3D spheroids and microtissues through the quantification of intracellular ATP, but the measurement requires sample processing and is therefore inherently endpoint-based for a given culture (Kijanska and Kelm, 2016). Fluorescence-based imaging can provide spatial information on cell number, viability, or cell state, but repeated fluorescence exposure in live-cell experiments can introduce phototoxicity and alter sample physiology (Icha et al., 2017). Consequently, endpoint assays remain important biological reference measurements, but they provide limited information about how treatment-associated phenotypic changes develop over time (Colling et al., 2024), (Dunnington et al., 2025). They also do not directly describe how heterogeneous morphological populations reorganise during treatment.

Label-free brightfield (BF) microscopy is attractive for longitudinal assessment of treatment response because images can be repeatedly acquired without introducing fluorescent labels. Several studies have shown that BF images contain treatment-relevant phenotypic information. Kobayashi et al. combined high-throughput BF imaging with machine learning to detect cellular drug responses (Kobayashi et al., 2017). Spiller et al. used label-free imaging features and machine learning to analyse drug response in patient-derived tumour organoids (Spiller et al., 2021), while CancerCellTracker used BF time-lapse microscopy to detect and track cancer cells and quantify drug-response-related changes over time (Jiang et al., 2022). More recently, OrBITS demonstrated automated label-free kinetic monitoring of patient-derived organoids and validated imaging-derived drug-response measurements against established assays, including CTG 3D (Deben et al., 2023). Related work using phase-contrast imaging has also demonstrated non-destructive, label-free viability assessment of 3D cancer spheroids using deep learning, with spheroid morphology showing strong correspondence with fluorescence-derived viability (Chiang et al., 2024). Together, these studies demonstrate the potential of label-free imaging for functional drug-response analysis. However, many of these approaches have largely focused on 2D images, tracked cells, or organoid/spheroid-level summary measurements.

Such representations can capture overall treatment effects but may obscure changes in the relative abundance of distinct object-level morphological phenotypes within heterogeneous 3D populations.

Treatment responses within 3D cultures can be phenotypically heterogeneous, with terapeutic perturbation altering multiple morphological characteristics, including cell size, shape, texture, intensity distribution and boundary characteristics. Importantly, individual cell subpopulations may respond to treatments to different extents. Image-based morphological profiling has shown that such multidimensional cellular phenotypes can provide rich signatures of chemical and genetic perturbations and can capture information complementary to conventional molecular or viability readouts (Bray et al., 2016), (Chandrasekaran et al., 2024), (Way et al., 2021). However, representing a heterogeneous population using only mean single-cell features can obscure information about distinct subpopulations and treatment-associated shifts in their relative abundance (van Dijk et al., 2024). Population-level representations that retain single-cell heterogeneity are therefore increasingly being explored in image-based profiling (van Dijk et al., 2024), (Murthy et al., 2025). For longitudinal drug-response studies, an important unresolved question is how cell populations redistribute over time in response to treatment, how these changes vary with drug concentrations and cancer model, and whether population-level morphological distributions retain information that may be lost through simpler population summaries.

The central analytical challenge addressed here is how to transform the large collections of segmented 3D objects into a population-level representation that preserves treatment-associated heterogeneity that can be followed longitudinally. Rather than summarising each condition using only mean feature values, we represent segmented objects using a morphological Bag-of-Words (BoW) framework. BoW representations have previously been adapted to biological imaging by clustering local or cell-level descriptors into visual vocabularies and representing a specimen through the frequency distribution of these vocabulary states (Rana et al., 2021), (Wiliem et al., 2015). In the present study, each segmented 3D object is described by quantitative BF-derived features spanning geometry, intensity distribution, local contrast, boundary characteristics, and multiscale texture and assigned to a morphological vocabulary state. Each treatment condition is then represented by the distribution of its cells across these states. This enables treatment response to be examined as longitudinal redistribution of population morphology rather than only as a change in cellular burden or a population-average feature value. Changes in population morphology are quantified using Jensen-Shannon (JS) distance, a symmetric measure of dissimilarity between probability distributions that has previously been used to compare heterogeneous single-cell population distributions (Amir et al., 2013), (Arsenio et al., 2014), (Jacob et al., 2026), followed by baseline correction relative to the corresponding 0 h condition.

Accordingly, the gap addressed in this study is the limited understanding of how heterogeneous 3D morphological populations reorganise during treatment and how these changes evolve across dose, time, and cancer model. Although label-free imaging studies have demonstrated drug-response-related phenotypic changes, longitudinal population-state representations that preserve cell-level heterogeneity remain comparatively underexplored. To address this gap, we developed a label-free longitudinal population morphology-profiling framework (Fig. 1) across four 3D cancer model datasets. The framework integrates volumetric object extraction, multidimensional morphological characterisation, population-state modelling, and independent biological endpoint association. The main contributions of this study are:

**Fig 1.**
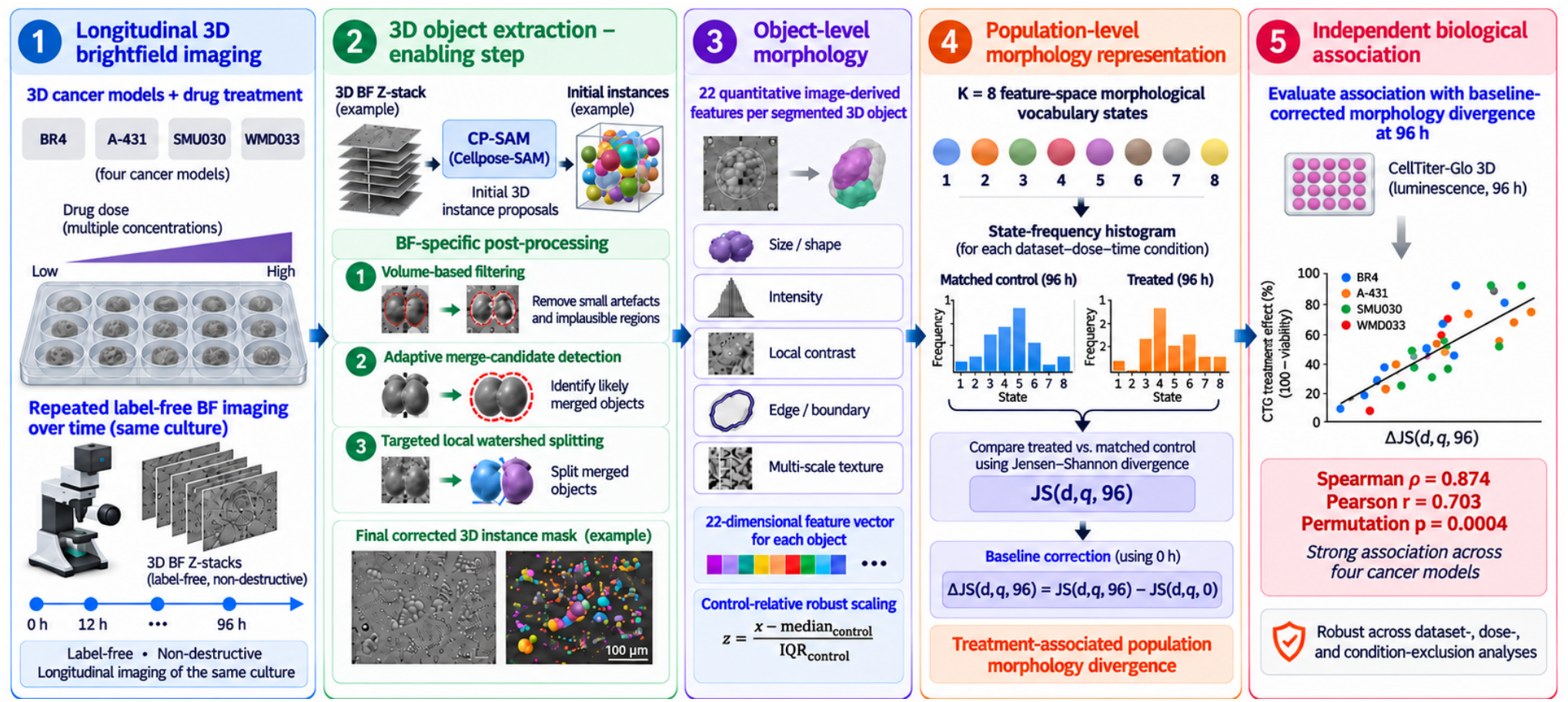
Overview of the longitudinal 3D BF morphology-profiling framework. Repeated BF Z-stacks from treated and matched-control 3D cultures are processed to obtain 3D object masks. Each object is represented by 22 BF-derived morphology features and assigned to one of eight shared morphology states. Condition-level state distributions are compared with matched controls using baseline-corrected Jensen–Shannon distance, and 96-h morphology response is evaluated against independent CTG 3D treatment effect.

1. **Longitudinal population morphology profiling in 3D cancer models**. A shared morphological state representation is used to characterise treatment-associated redistribution of heterogeneous cell populations across dose and time.
2. **Morphology-state characterisation across treatment conditions**. Treatment response is examined in terms of which morphological states change, when those changes emerge, and how their temporal patterns differ across cancer models and treatment doses.
3. **Biological relevance and analytical robustness**. The population-level morphology response is evaluated against independent CTG 3D treatment effect, with sensitivity and systematic exclusion analyses used to assess the robustness of the observed association.

## 2. Methods

### 2.1. Datasets and endpoint measurements

Longitudinal 3D BF Z-stack data were analysed from four cancer model datasets: BR4, A-431, SMU030R, and WMD033 (Carlino et al., 2014). The 3D bioprinted models were generated using the RASTRUM™ 3D bioprinter (Inventia Life Science) as described previously (Du et al., 2023). BR4 melanoma cells were treated with trametinib (0.5, 1, 2, 4, or 8 nM; DMSO control), A-431 epidermoid carcinoma cells with cisplatin (1, 2, 5, 10, or 20 *µ*M; sodium chloride control), and the patient-derived melanoma models SMU030R and WMD033 with dabrafenib/trametinib combinations at a fixed 10:1 ratio (15.625/1.565, 31.25/3.125, 62.5/6.25, 125/12.5, and 250/25 nM; DMSO control). All models were bioprinted at approximately 3,000 cells per plug (6.25 *×* 10^6^ cells/mL); BR4 used Px03.28 matrix, whereas A-431, SMU030R, and WMD033 used Px01.28. BR4 and A-431 cultures were maintained for 24 h before drug treatment, whereas SMU030R and WMD033 were maintained for 6 days before treatment. SMU030R was derived from a progressing melanoma lesion following resistance to dabrafenib/trametinib, whereas WMD033 was derived from a pre-treatment melanoma biopsy. Longitudinal BF Z-stacks were acquired repeatedly over the treatment period and used for object-level morphology profiling. In short, brightfield imaging was captured using the Zeiss Cell Discoverer 7, capturing brightfield imaging every 12 hours at a fixed 10-*µ*m z-step size.

BR4 was imaged using one tile region per model, whereas A-431, SMU030R, and WMD033 were imaged using four tile regions. CellTiter-Glo 3D (CTG 3D) was used as the independent biochemical endpoint, providing an ATP-dependent measure of metabolically active viable cellular burden. CTG 3D measurements comprised four technical replicates for BR4 and A-431 and three for SMU030R and WMD033; background-corrected endpoint values were normalised to the corresponding untreated or vehicle-control condition.

### 2.2 3D object extraction and morphology features

Longitudinal BF Z-stacks were segmented into labelled 3D object masks using our previously developed Cellpose-SAM (CP-SAM)-based BF object-extraction workflow with targeted post-processing (Sindhu et al., 2026). The volumetric instance proposals generated by CP-SAM, were refined by BF-specific filtering and selective correction of likely merged objects. For each segmented 3D object, quantitative features were calculated from the corresponding voxels in the min-max-normalised BF volume. Rather than attempting exhaustive feature engineering, we selected an interpretable set of descriptors that could be measured directly from label-free BF images without fluorescent labels, cell tracking, or endpoint supervision. The feature panel was designed to capture complementary dimensions of cell morphology and BF appearance: (1) geometry, (2) intensity distribution, (3) local edge and neighbourhood contrast, (4) boundary characteristics, and (5) multiscale texture. These feature categories were chosen to provide a compact, complementary representation of treatment-associated structural and appearance changes, independent of downstream biological endpoints.

#### Geometry (3 features)

Three geometric descriptors were used: cell volume, defined as the number of voxels belonging to the segmented instance; extent, defined as the ratio of cell volume to its 3D bounding-box volume; and elongation, from the largest and smallest eigenvalues of the 3D inertia tensor. These descriptors provide measures of object size, bounding-box occupancy, and shape anisotropy.

#### Intensity distribution (6 features)

BF appearance within each ce was represented using mean intensity, intensity standard deviation, coefficient of variation, the 10th and 90th intensity percentiles, and a robust intensity range defined as *P*_90_ *− P*_10_. The percentile-based range was used instead of the full maximum-minimum range to reduce sensitivity to isolated extreme voxel intensities.

#### Local edge and neighbourhood contrast (5 features)

Local structural information was characterised using Scharr edge (Scharr, 2000) magnitude computed independently on each axial slice, from which the mean and standard deviation of edge response were calculated within each 3D object. To additionally describe contrast between an object and its immediate surroundings, a local neighbourhood ring was generated by two iterations of 3D binary dilation using a 3 *×* 3 *×* 3 structuring element, followed by removal of the original object mask. Three descriptors were obtained from this region: ring mean intensity, object-to-ring intensity contrast,which normalised the object-ring intensity difference by local ring variability. The local ring was restricted to the immediate object neighbourhood so that these descriptors reflected local BF contrast rather than global image intensity differences.

#### Boundary characteristics (2 features)

Boundary-related morphology was represented by the fraction of object voxels belonging to the boundary and the mean Scharr response along that boundary. The boundary was defined as the difference between the original object mask and its 3D-eroded interior using a 3 *×* 3 *×* 3structuring element. These measurements provide complementary information about relative boundary contribution and local boundary sharpness.

#### Multiscale texture (6 features)

Multi-scale texture was characterised using the absolute 3D Laplacian-of-Gaussian (LoG) response at σ = 1, 2, and 3. These scales were used to capture BF texture variation over progressively broader spatial neighbourhoods. For each scale, the mean and standard deviation of the LoG response within the segmented object were retained, yielding six texture descriptors. In total, each object was represented by 22 BF-derived features: three geometry features, six intensity-distribution features, five local edge and neighbourhood-contrast features, two boundary-characteristic features, and six multiscale-texture features. Object centroid coordinates were calculated during feature extraction but were excluded from the morphology representation because absolute image position reflects acquisition geometry and spatial location rather than intrinsic object morphology. Across the four datasets, feature extraction yielded 246,562 usable segmented objects: 25,751 from BR4, 55,591 from A-431, 75,103 from SMU030R, and 90,117 from WMD033. Each object therefore entered the subsequent matched-control scaling and population-level morphology analysis as a common 22-dimensional feature vector.

### 2.3. Population morphology-state representation

Because the four datasets differed in cell type, imaging appearance, treatment, and baseline feature distributions, each feature was standardised relative to the matched control from the same dataset and imaging timepoint. Specifically, each object feature value was centred by subtracting the corresponding control median and scaled by the control interquartile range (IQR); for features with an IQR *≤* 10^−12^, the denominator was set to 1 to avoid numerical instability. This matched-control scaling reduced dataset- and timepoint-specific differences while preserving treatment-associated deviations from contemporaneous controls. No feature clipping or object subsampling was applied in the primary analysis. The resulting 22-dimensional matched-control-scaled morphology vector for object (i), denoted (**z**_*i*_), was encoded using a shared morphological Bag-of-Words (BoW) representation. All usable objects were pooled and clustered using MiniBatch K-means, with (K=8) selected independently of CTG using morphology-only criteria described in Section 2.5. Each cluster centroid defined a recurring morphology state, and each object was assigned to its nearest centroid,

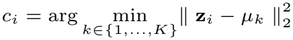

where *µ*_*k*_ denotes the centroid of morphology state *k*. MiniBatch K-means was fitted using a batch size of 4096, 20 initialisations, and a fixed random seed of 42. All 246,562 usable segmented objects contributed to vocabulary construction and subsequent state assignment. For each dataset *d*, treatment condition *q*, and timepoint *t*, the assigned object states were converted into a normalised morphology-state distribution,

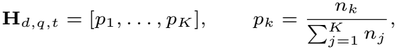

where *n*_*k*_ is the number of objects assigned to morphology state *k* in that condition. Each condition was therefore represented by the relative abundance of recurring morphology states rather than a population-average feature vector, preserving treatment-associated changes in population composition.

### 2.4. Morphology divergence and CTG association

Treatment-associated population change was quantified by comparing each treated morphology-state distribution with its matched control at the same timepoint using Jensen–Shannon distance. For dataset (d), treatment condition (q), and timepoint (t), let *P* = **H**_*d,q,t*_ denote the treated morphology-state distribution and *Q* = **H**_*d*,ctrl,*t*_ the corresponding matched-control distribution. The JS distance was calculated as,

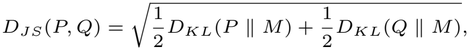

where (M) is the midpoint distribution and (*D*_*KL*_) denotes the Kullback–Leibler divergence. To account for treated-control differences already present at baseline, JS distance was corrected relative to 0 h,

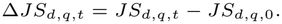

A positive Δ*JS* indicates that the treated morphology state distribution was farther from its matched control at the given time point than at baseline; Δ*JS* was used as the primary longitudinal measure of population morphology.

To evaluate whether the distributional representation retained information beyond simpler population summaries, three additional 96 h imaging-derived measures were calculated. Population-average morphology was quantified as the Euclidean distance between the treated and matched-control mean 22-dimensional robust-scaled feature vectors, followed by baseline correction relative to 0 h. Object-count burden and segmented-volume burden were expressed as the percentage reduction relative to the same-timepoint matched control and similarly corrected for the corresponding 0 h treated-control difference.

At 96 h Δ*JS* was compared with independent CTG 3D treatment effect, defined as the percentage reduction in CTG viability relative to the matched control. CTG viability was calculated as the mean of the available technical replicates after control normalisation. The analysis included five treated doses from each of four datasets ((n=20) dataset-dose conditions); these observations represent experimental conditions rather than independent biological replicates. Association between 96 h Δ*JS* and CTG treatment effect was quantified across 20 treated dataset–dose conditions, comprising five treated doses from each of the four datasets, using Spearman and Pearson correlations. Because observations were nested within datasets, significance was assessed using a within-dataset permutation test in which CTG treatment-effect values were permuted among doses only within the same dataset. For each of 10,000 permutations, CTG treatment-effect values were shuffled among doses within the same dataset and the pooled Spearman correlation was recalculated. A two-sided permutation *p*-value was then estimated from the proportion of permuted correlations whose absolute value was at least as large as the observed correlation. A fixed random seed of 42 was used for reproducibility.

### 2.5. Robustness and sensitivity analyses

Robustness of the 96h morphology-CTG association was evaluated using three systematic exclusion analyses: leave-one-dataset-out, leave-one-dose-position-out, and leave-one-condition-out. For leave-one-dataset-out analysis, each dataset was removed in turn. For leave-one-dose-position-out analysis, treated doses were ranked from lowest to highest within each dataset and the corresponding dose rank was simultaneously removed from all four datasets. For leave-one-condition-out analysis, each of the 20 individual dataset-dose observations was removed in turn. Spearman and Pearson correlations and within-dataset permutation (p)-values were recalculated for each exclusion. Vocabulary size was selected independently of CTG using morphology-only clustering criteria. Candidate values *K* = *{*4, 6, 8, 10, 12, 14, 16*}* were evaluated using within-cluster inertia, an objective knee estimate of the inertia curve, silhouette score, Davies-Bouldin index, Calinski-Harabasz score, repeated-fit stability quantified using pairwise adjusted Rand index (ARI), and cluster occupancy. *K* = 8 corresponded to the objective inertia knee and was fixed as the operating vocabulary before CTG association analysis (Supplementary Fig. S1 and Table S1).

Sensitivity to the population-distance formulation was assessed by comparing raw and baseline-corrected JS distance with an optimal-transport (OT) distance using the same *K* = 8, 22-feature representation. For OT, Euclidean distances between morphology-state centroids served as the transport cost matrix. JS and OT were therefore compared using the same 22-feature vocabulary, without clipping or object subsampling and using all 246,562 usable objects. Feature-representation sensitivity was evaluated using 9-, 14-, and 22-feature representations under a common *K* = 8 sensitivity configuration. The 22-feature representation corresponded to the complete feature panel used in the primary analysis. The 9-feature representation was a correlation-pruned subset, whereas the 14-feature representation provided an intermediate reduced feature set for sensitivity analysis. Preprocessing sensitivity compared an earlier configuration using feature clipping and condition-balanced sampling with the final unrestricted analysis using all objects without clipping or sampling. Because clipping and sampling were changed jointly, their individual effects were not estimated separately. These analyses assessed internal robustness to dataset composition and major representation choices rather than external generalisability.

## 3. Results

### 3.1. Shared morphology state phenotypes

The shared *K* = 8 morphological vocabulary partitioned the 22-dimensional feature space into recurring object-level morphology states with distinct combinations of geometry, intensity distribution, local edge and neighbourhood contrast, boundary characteristics, and multiscale texture (Fig. 2).

**Fig 2.**
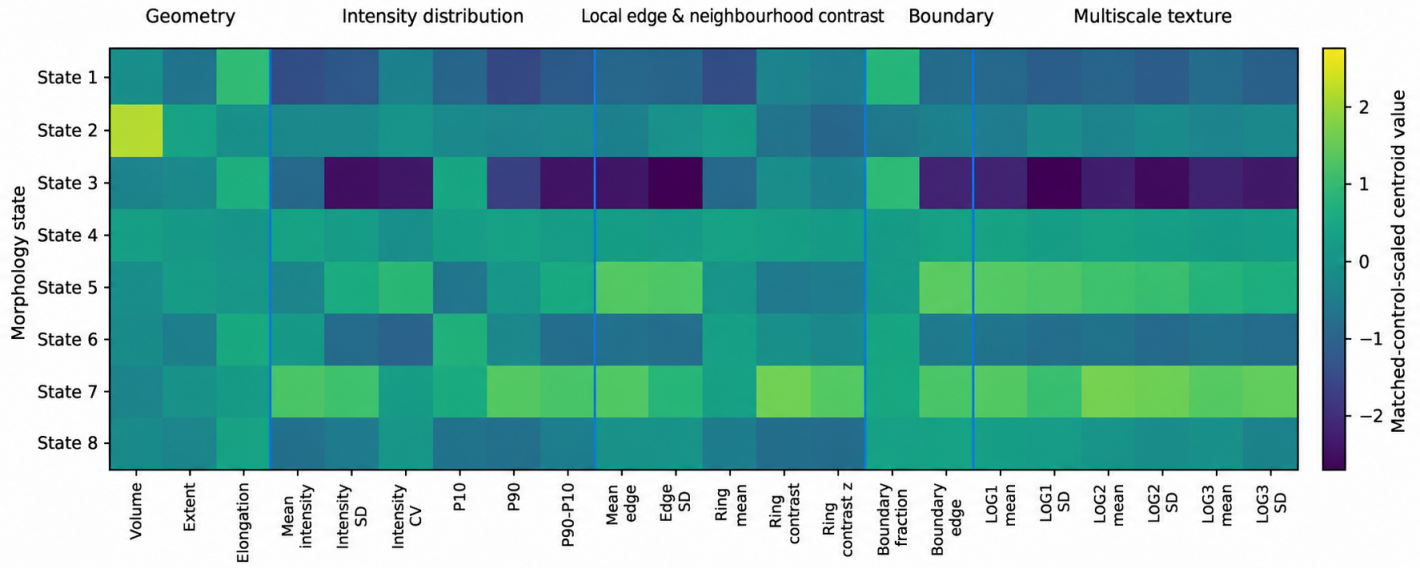
Shared morphology-state vocabulary: Heatmap of 8 state centroids across 22 matched-control-scaled BF-derived features grouped by feature family

**Fig 3.**
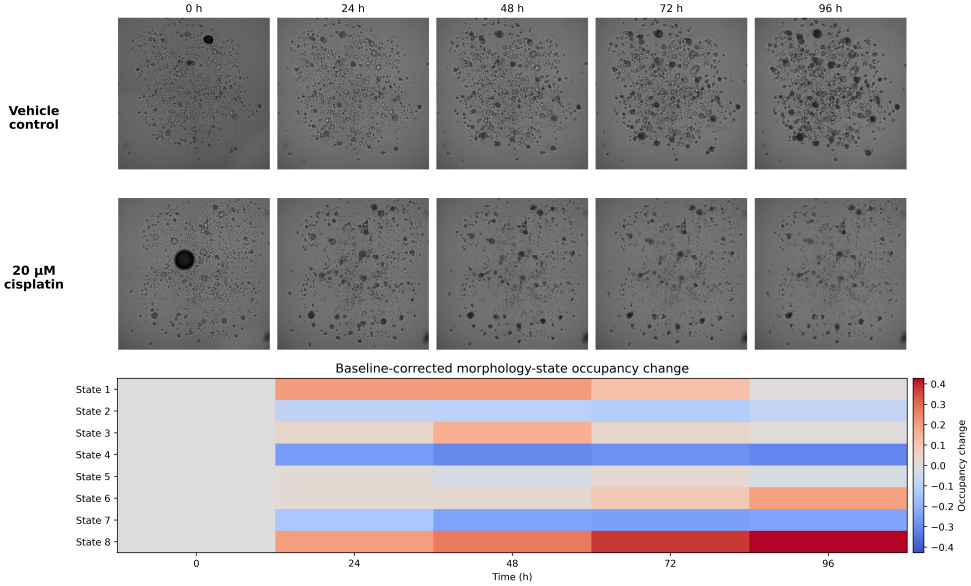
Representative longitudinal population-morphology response in A-431 treated with 20 *µ*M cisplatin

Examination of the state centroids showed distinct profiles across several features describing object morphology and BF appearance. For example, State 2 was characterised primarily by greater object volume, State 5 by stronger edge, boundary-edge, and fine-scale texture responses, and State 7 by comparatively strong multiscale texture responses. State 1 showed relatively greater elongation and boundary contribution together with lower BF intensity, whereas State 3 was characterised by comparatively lower intensity, edge variability, and multiscale texture variability. These states therefore provide a compact representation of recurring patterns within the heterogeneous object population. Importantly, they are computational partitions of BF-derived morphology rather than biologically defined cell states; subsequent analyses therefore examine changes in their relative abundance without assigning specific cellular identities or mechanisms.

### 3.2. Morphology-state redistribution varies by model and dose

At the highest treatment dose in each model, treatment altered the relative abundance of the shared morphology states over time, with distinct temporal patterns across the four cancer models. At the highest treatment dose, BR4 showed progressively increasing redistribution, culminating at 96 h in enrichment of States 5 and 8 and depletion of States 4 and 6. A-431 exhibited an earlier and more pronounced shift, with substantial redistribution evident by 24–36 h and a persistent increase in State 8 together with depletion of States 4 and 7 toward the endpoint. In contrast, SMU030R showed a smaller and more transient pattern, characterised mainly by enrichment of State 3 and depletion of State 4, whereas WMD033 displayed a more gradual response with progressive enrichment of States 5 and 8 and depletion of State 4 (Fig. 4).

**Fig 4.**
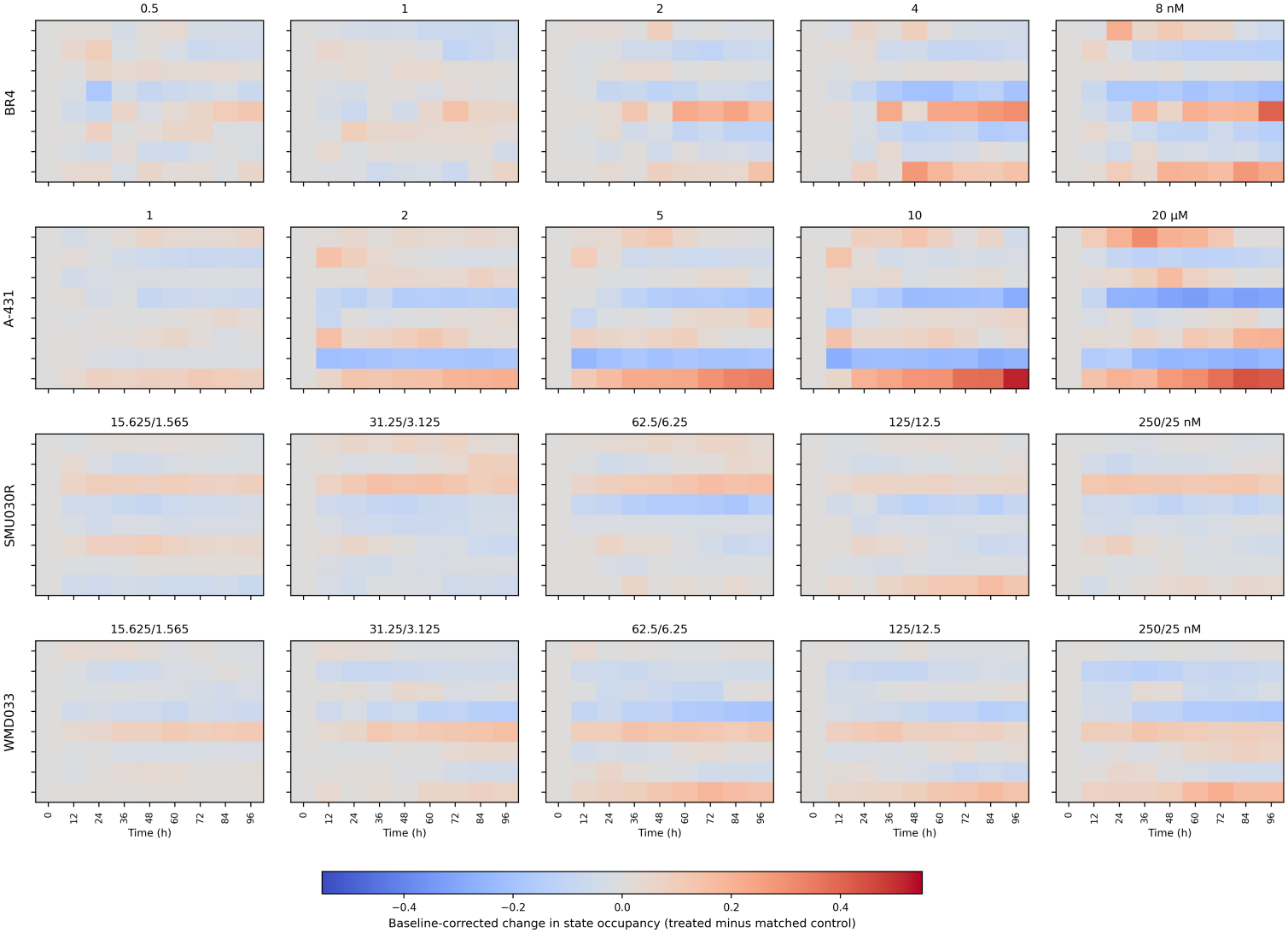
Dose- and time-dependent morphology-state redistribution across all treated conditions.

To illustrate how these population-level changes relate to the underlying BF appearance, A-431 treated with 20 *µ*M cisplatin is shown as a representative longitudinal example in Fig. 3. The BF images show pronounced treatment-associated changes in cellular abundance and appearance over 0–96 h, while the corresponding morphology-state representation reveals structured redistribution across multiple states. State 8 became progressively enriched, whereas States 4 and 7 were depleted, with later enrichment of State 6. At 96 h, the baseline-corrected occupancy changes were +0.427 for State 8 and +0.199 for State 6, compared with *−*0.307 for State 4 and *−*0.238 for State 7. Thus, the longitudinal response involved coordinated changes in population composition in addition to the visually apparent change in cellular burden.

The magnitude and composition of morphology-state redistribution also varied with treatment concentration and cancer model (Fig. 4). BR4 showed increasingly pronounced redistribution at higher trametinib concentrations, with enrichment of States 5 and 8 and depletion of State 4 becoming more evident at the higher doses. A-431 showed the strongest dose-dependent redistribution, particularly at 10 and 20 *µ*M cisplatin, characterised by progressive enrichment of State 8 and depletion of States 4 and 7. In contrast, SMU030R showed smaller and more transient dose-dependent changes, while WMD033 displayed a more gradual pattern across treatment concentrations. These results demonstrate that treatment-associated population change was not characterised by a single common morphological trajectory, but by model- and dose-specific combinations of morphology-state enrichment and depletion over time. Corresponding aggregate population-divergence trajectories are provided in Supplementary Fig. S2.

### 3.3. Distributional morphology beyond averages and burden

To assess whether morphology-state modelling retained information beyond simpler population summaries, the 96 h distributional morphology response was compared with a population-average 22-feature morphology distance and two burden-based measures derived from the same object populations (Fig. 5). The 96 h correlations were calculated by pooling all 20 treated dataset–dose conditions, comprising five treated doses from each of the four cancer model datasets. The baseline-corrected morphology-state distance showed the strongest rank association with CTG 3D treatment effect (( Spearman’s *ρ* =0.874), (Pearson’s r=0.703), within-dataset permutation (p=0.0004)). In comparison, the distance based on mean morphology features showed a substantially weaker association ((*ρ* =0.460), (r=0.391), (p=0.0448)). Across the tested conditions, changes in the distribution of morphology states tracked CTG 3D treatment effect more closely than shifts in mean morphology features. Burden-based summaries also captured treatment response, but showed different levels of correspondence with CTG. Baseline-corrected object-count burden yielded (*ρ* =0.756) and (r=0.778) (p=0.0003), whereas segmented-volume burden yielded (*ρ* =0.585) and (r=0.599) ((p=0.0001)). The distributional morphology response was only moderately associated with object-count burden (*ρ* =0.618)) and segmented-volume burden ((*ρ* =0.429), indicating that morphology-state redistribution was related to, but not redundant with, changes in cellular burden. Thus, morphology-state distance showed the strongest rank association with CTG among the tested imaging-derived summaries, whereas object-count burden showed the strongest linear association. Morphology-state redistribution was therefore related to, but not redundant with, simpler cellular-burden measurements.

**Fig 5.**
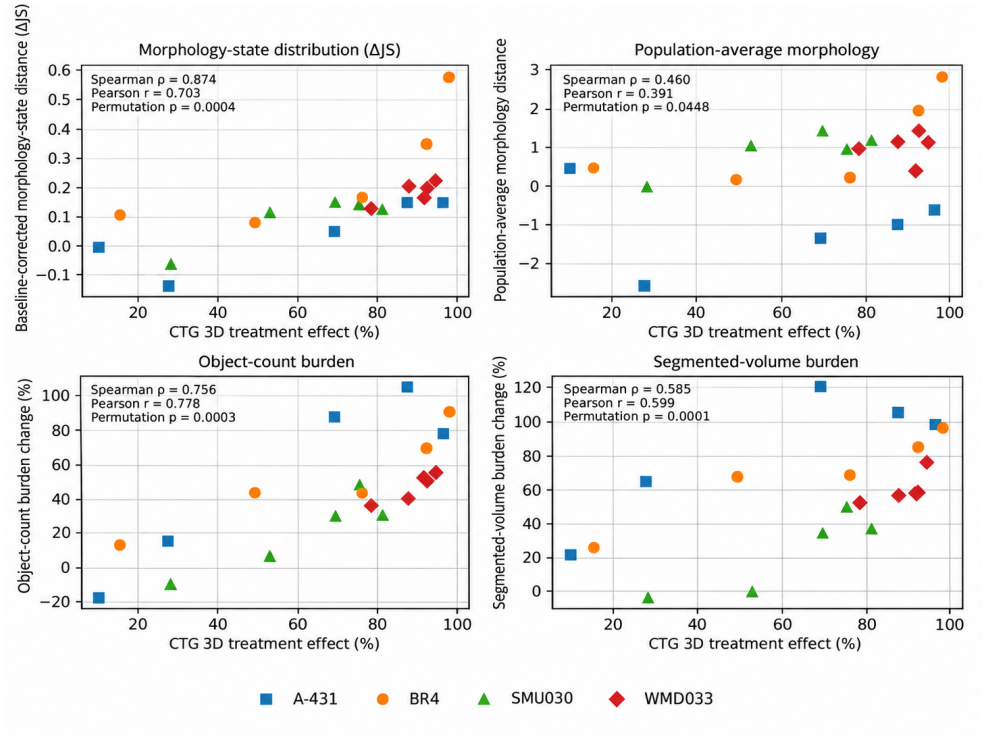
Association of BF-derived population summaries with CTG 3D treatment effect at 96 h

### 3.4. Robustness and sensitivity of the morphology-CTG association

To assess whether the 96 h association between morphology-state divergence and CTG 3D treatment effect was disproportionately influenced by particular observations, three systematic exclusion analyses were performed (Table 1). The association remained positive after exclusion of each complete dataset, with Spearman correlations ranging from 0.839 to 0.914 and Pearson correlations from 0.665 to 0.875. Similarly, excluding corresponding relative dose positions across all datasets yielded (*ρ* =0.826–0.909), while leave-one-condition-out analysis yielded (*ρ* =0.853–0.925). Within-dataset permutation tests remained significant in all exclusion analyses (p=0.0001–0.0067). These results indicate that the pooled morphology-CTG relationship was distributed across datasets, dose levels, and treatment conditions rather than being driven by a single influential subset.

**Table 1.** Robustness of the 96 h morphology–CTG association to systematic data exclusion.

| Analysis | Conditions retained | Spearman *ρ* | Pearson *r* | Permutation *p* |
|---|---|---|---|---|
| Primary pooled | 20 | 0.874 | 0.703 | 0.0004 |
| Leave-one-dataset-out | 15 each | 0.839–0.914 | 0.665–0.875 | 0.0003–0.0038 |
| Leave-one-dose-position-out | 16 each | 0.826–0.909 | 0.640–0.767 | 0.0005–0.0067 |
| Leave-one-condition-out | 19 each | 0.853–0.925 | 0.655–0.766 | 0.0001–0.0007 |

*Note:* Permutation *p*-values correspond to the pooled Spearman correlation recalculated using within-dataset permutation of CTG treatment effects.

The primary morphology–CTG association was also examined under alternative representation and preprocessing choices. Vocabulary size was selected independently of CTG using morphology-only clustering criteria. Although no single *K* was favoured by all clustering indices, *K* = 8 was identified as the knee of the inertia curve while maintaining repeated-fit stability comparable to coarser representations and avoiding the lower state occupancy observed at larger vocabulary sizes. The morphology–CTG association remained similar across the 9-, 14-, and 22-feature representations (*ρ* = 0.853, 0.845, and 0.872, respectively). Joint removal of feature-value clipping and condition-balanced sampling also produced little change in the rank association (*ρ* = 0.874 versus 0.872). Population-distance formulation had a larger influence: baseline-corrected JS distance yielded *ρ* = 0.874, whereas baseline-corrected OT distance yielded *ρ* = 0.456. Detailed configuration-specific results are provided in Supplementary Table S2.

## 4. Discussion

This study characterised drug response in 3D cancer models as longitudinal redistribution of heterogeneous population morphology rather than as a single population-average measurement. The shared morphology-state representation revealed distinct temporal and dose-dependent response patterns across the four datasets, with different combinations of state enrichment and depletion indicating that treatment-associated morphological change was not governed by a common trajectory. A key finding was that distributional morphology retained information that was attenuated by population averaging. The morphology-state representation showed the strongest rank association with CTG among the tested imaging-derived summaries, while remaining only moderately associated with object-count and segmented-volume burden. Burden-based measures nevertheless remained informative, indicating that morphology-state redistribution should be interpreted as complementary to cellular burden rather than as a replacement for it. This distinction is important because changes in population composition may occur even when overall cellular amount changes less substantially.

The association with CTG provides independent support for the biological relevance of the imaging-derived morphology response. CTG reflects metabolically active viable burden, whereas Δ*JS* measures redistribution of BF-derived morphology states; the two measures are therefore related but not equivalent. The stronger rank than linear association suggests that morphology-state redistribution more consistently preserved the ordering of treatment effects than their exact biochemical magnitude. The longitudinal design further provides information that endpoint assays cannot capture. Response timing differed across models, with relatively early redistribution in A-431, progressive changes in BR4, a more transient pattern in SMU030R, and a gradual response in WMD033. Importantly, similar overall Δ*JS* values can arise from different patterns of morphology-state enrichment and depletion. State-occupancy profiles therefore complement the aggregate divergence score by revealing how the composition of the morphological population changes. For example, the A-431 response in Fig. 3 involved enrichment of State 8 together with depletion of States 4 and 7, illustrating that a similar magnitude of population divergence can reflect different underlying morphology-state compositions. Complete dose-level state-redistribution patterns are shown in Fig. 4 with corresponding aggregate Δ*JS* trajectories provided in Supplementary Figure S2.

The morphology-CTG relationship remained stable under systematic data exclusion and alternative feature and preprocessing configurations, supporting internal robustness. Sensitivity to the population-distance formulation was greater, reinforcing the choice of JS for the primary analysis while indicating that distance formulation remains an important analytical consideration. Several limitations remain. The endpoint analysis comprised 20 treated dataset-dose conditions, and broader validation across independent biological replicates, additional cancer models, treatment classes, and imaging settings is required. The inferred morphology states are computational rather than biologically defined and will require marker-based validation. Because individual cells were not tracked, state redistribution cannot be attributed to direct state transitions, selective loss, proliferation, or other population processes. Finally, CTG validation was concentrated at 96 h; the present study characterises longitudinal morphology but does not establish prospective early prediction. Overall, longitudinal population morphology profiling provides a complementary, non-destructive view of drug response by revealing how heterogeneous 3D cell populations reorganise across time and treatment conditions.

## 5. Conclusion

This study demonstrates that longitudinal label-free 3D BF imaging can characterise drug response as redistribution of heterogeneous population morphology. A shared morphology-state representation revealed model- and dose-dependent changes in population composition over time and retained treatment-response information that was substantially attenuated by population-average morphology. Morphology-state divergence was related to, but not redundant with, cellular-burden changes and showed a strong association with independent CTG 3D treatment effect. These findings position longitudinal population morphology profiling as a complementary phenotypic measurement rather than a replacement for established viability assays. With validation in larger independent cohorts and biological characterisation of the inferred morphology states, the approach may provide a useful framework for studying how heterogeneous 3D cancer populations reorganise during treatment.

## Conflict of interest

The authors declare that there are no competing interests.

## Acknowledgements

This work was supported by the Australian Cancer Research Foundation (ACRF) Centre for Advanced Cancer Modelling and the Cancer Institute NSW. The work was also funded by the Macquarie University BioInnovation Initiative Research Project Seed Funding Scheme. P.R. and S.L. are also supported by an Australian Melanoma Research Foundation (AMRF) Early Career Scientist Grant. This research was supported by the Commonwealth through an Australian Government Research Training Program Scholarship [DOI: https://doi.org/10.82133/C42F-K220]

---

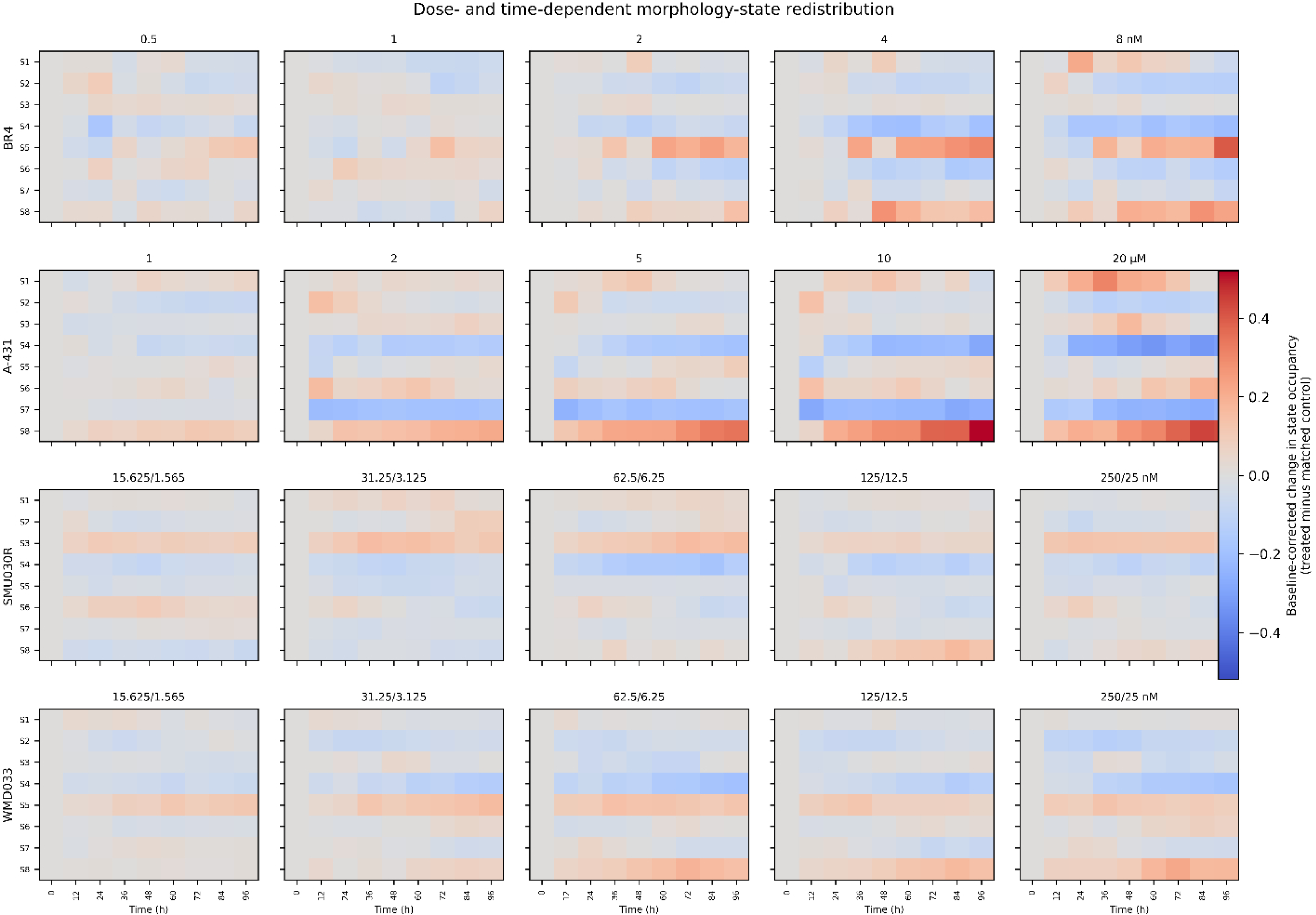

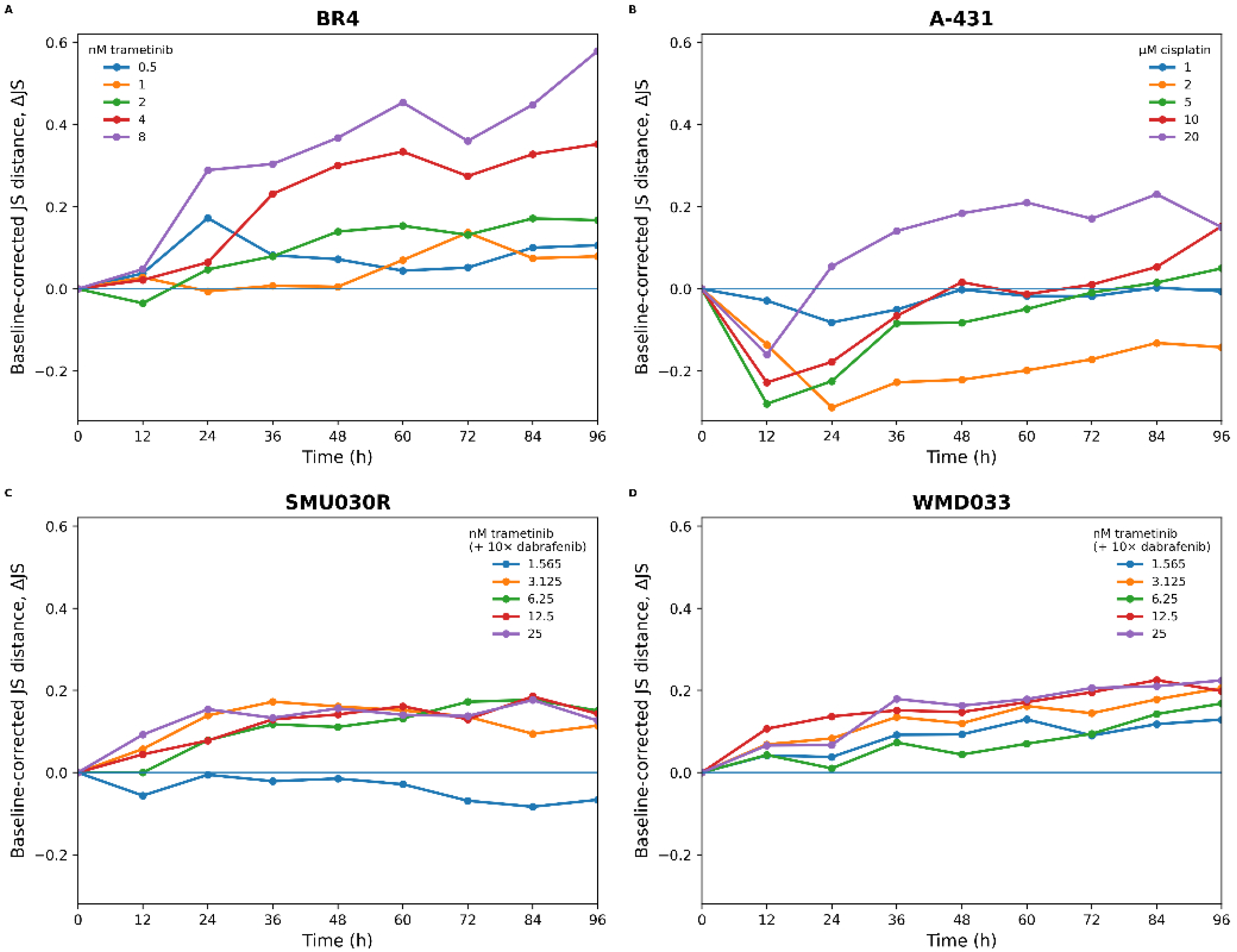

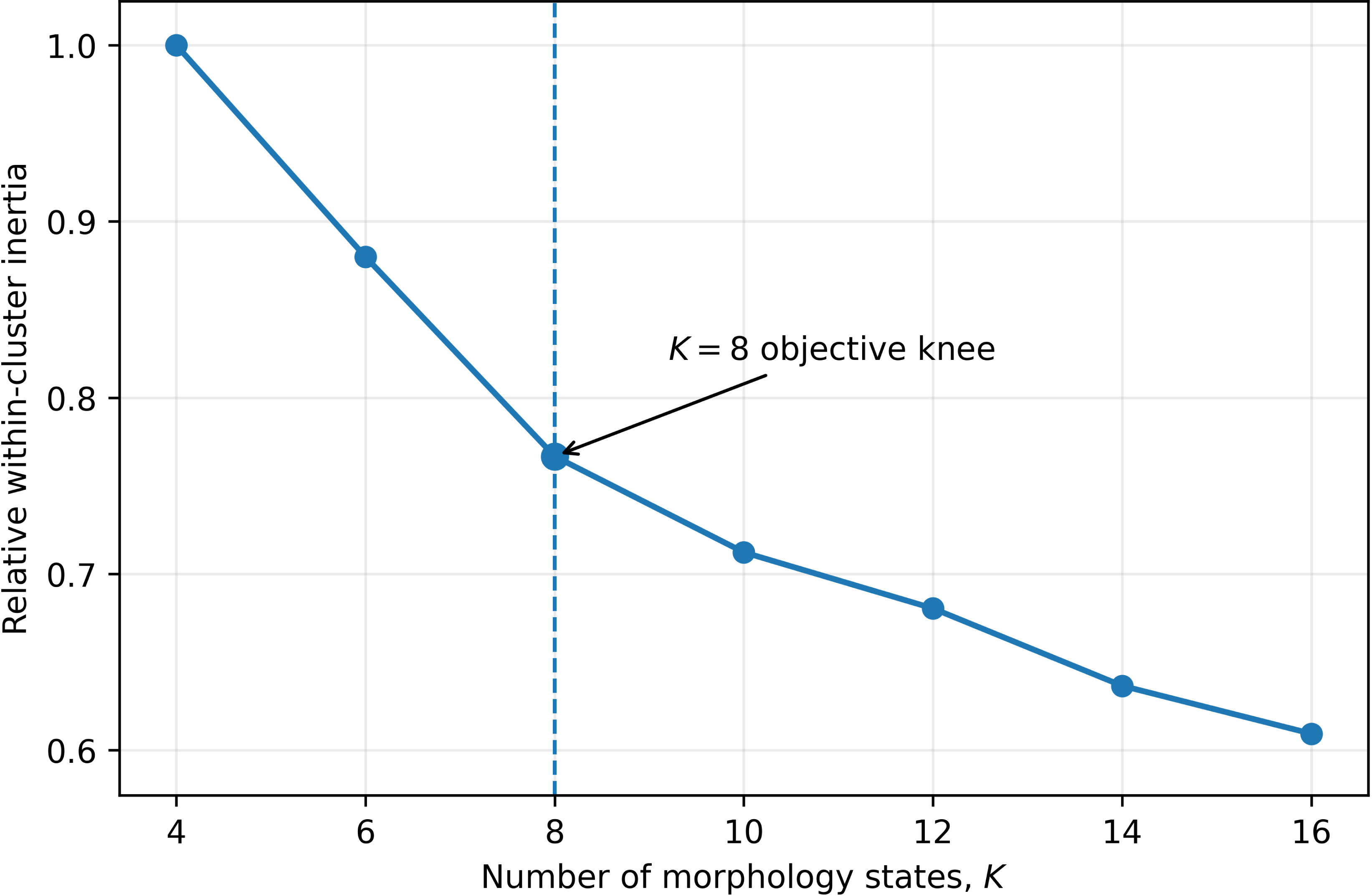

## Notes

### Competing Interest Statement

The authors have declared no competing interest.

