## Supplementary pdf for "Label-free longitudinal population morphology profiling of drug response in 3D cancer models"

*Bioinformatics,* 2026, pp. 1–3

**doi:**
Advance Access Publication Date: XX Month 2026
Supplementary Material


SUPPLEMENTARY MATERIAL

### Supplementary Material: Label-free longitudinal population morphology profiling of drug response in 3D cancer models


#### Abstract

Supplementary vocabulary-selection, sensitivity, and complete dose-level morphology analyses accompanying the manuscript.


#### Supplementary Material

##### Supplementary Methods S1. Endpoint-independent selection of morphology vocabulary size

Vocabulary size was selected independently of CTG 3D using the morphology-only clustering criteria described in Section 2.5. Candidate values were compared using within-cluster inertia, objective inertia-knee estimation, silhouette score, Davies–Bouldin index, Calinski–Harabasz score, repeated-fit pairwise adjusted Rand index (ARI), and minimum cluster occupancy. Detailed results are reported in Supplementary Table S1. $K = 8$ was retained as the operating vocabulary because it corresponded to the objective inertia knee while maintaining comparable stability and greater minimum occupancy than larger vocabularies.

**Table S1.** Endpoint-independent selection of morphology vocabulary size.

| $K$ | Objective inertia knee | Inertia reduction from previous $K$ (%) | Mean pairwise ARI | Minimum state occupancy (%) | Interpretation |
|---|---|---|---|---|---|
| 4 | No | – | 0.415 | 10.03 | Coarse morphology representation |
| 6 | No | 12.01 | 0.392 | 8.27 | Intermediate resolution |
| 8 | Yes | 12.86 | 0.414 | 6.75 | Selected operating vocabulary |
| 10 | No | 7.10 | 0.385 | 3.57 | Diminishing gain; reduced occupancy |
| 12 | No | 4.47 | 0.388 | 2.96 | Increasing fragmentation |
| 14 | No | 6.45 | 0.386 | 2.52 | Increasing fragmentation |
| 16 | No | 4.27 | 0.380 | 2.29 | Lowest stability and smallest occupancy |

*Note:* Silhouette, Davies–Bouldin, and Calinski–Harabasz indices were also evaluated but did not jointly identify a single optimal vocabulary size. Accordingly, $K = 8$ is interpreted as the selected operating resolution rather than a universally optimal clustering solution.

**Table S2.** Sensitivity of the 96 h morphology–CTG association to analysis configuration.

| Analysis dimension | Configuration | Spearman $\rho$ | Pearson $r$ | Permutation $p$ |
|---|---|---|---|---|
| Population distance | Raw JS | 0.824 | 0.724 | 0.0001 |
| Population distance | Baseline-corrected JS | 0.874 | 0.703 | 0.0004 |
| Population distance | Raw OT | 0.761 | 0.694 | 0.0003 |
| Population distance | Baseline-corrected OT | 0.456 | 0.474 | 0.0192 |
| Feature representation | 9 features | 0.853 | 0.761 | 0.0002 |
| Feature representation | 14 features | 0.845 | 0.662 | 0.0006 |
| Feature representation | 22 features | 0.872 | 0.714 | 0.0002 |
| Preprocessing | Clipping + balanced sampling | 0.872 | 0.714 | 0.0002 |
| Final analysis | 22 features, $K = 8$, baseline-corrected JS, no clipping, no sampling | 0.874 | 0.703 | 0.0004 |

*Note:* The 9-, 14-, and 22-feature comparisons were evaluated under a common sensitivity configuration and are therefore not numerically identical to the final unrestricted 22-feature analysis. Feature clipping and condition-balanced sampling were removed jointly; their individual effects were not estimated separately.


© The Author 2026. Published by Oxford University Press. All rights reserved. For permissions, please e-mail: journals.permissions@oup.com

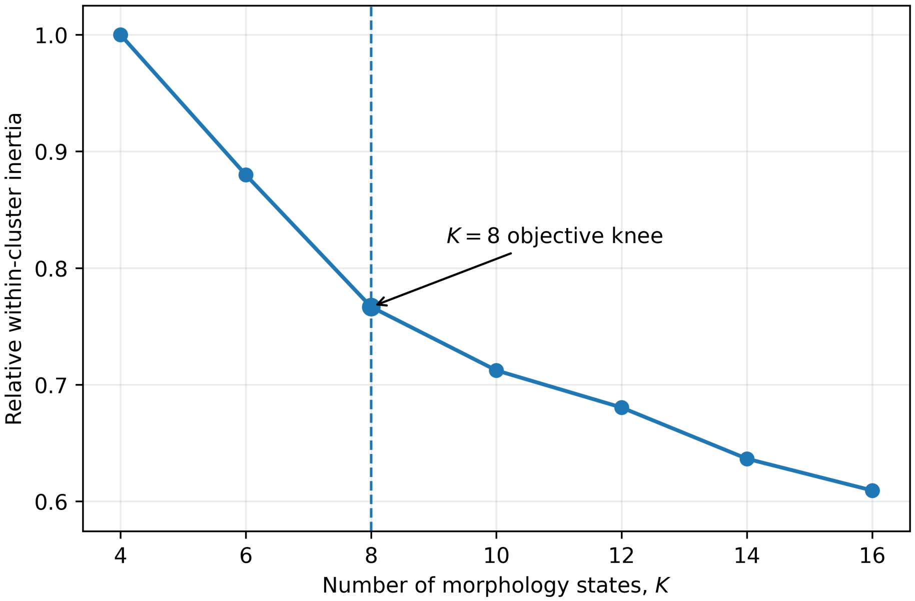


**Fig. S1.** Endpoint-independent selection of morphology vocabulary size. Relative within-cluster inertia is shown across candidate vocabulary sizes $K = \{4, 6, 8, 10, 12, 14, 16\}$, with inertia normalised to the value at $K = 4$. The objective knee of the inertia curve occurred at $K = 8$, which was therefore retained as the operating morphology vocabulary. Vocabulary-size selection was performed using morphology-only clustering criteria without CTG 3D or other biological endpoint measurements.

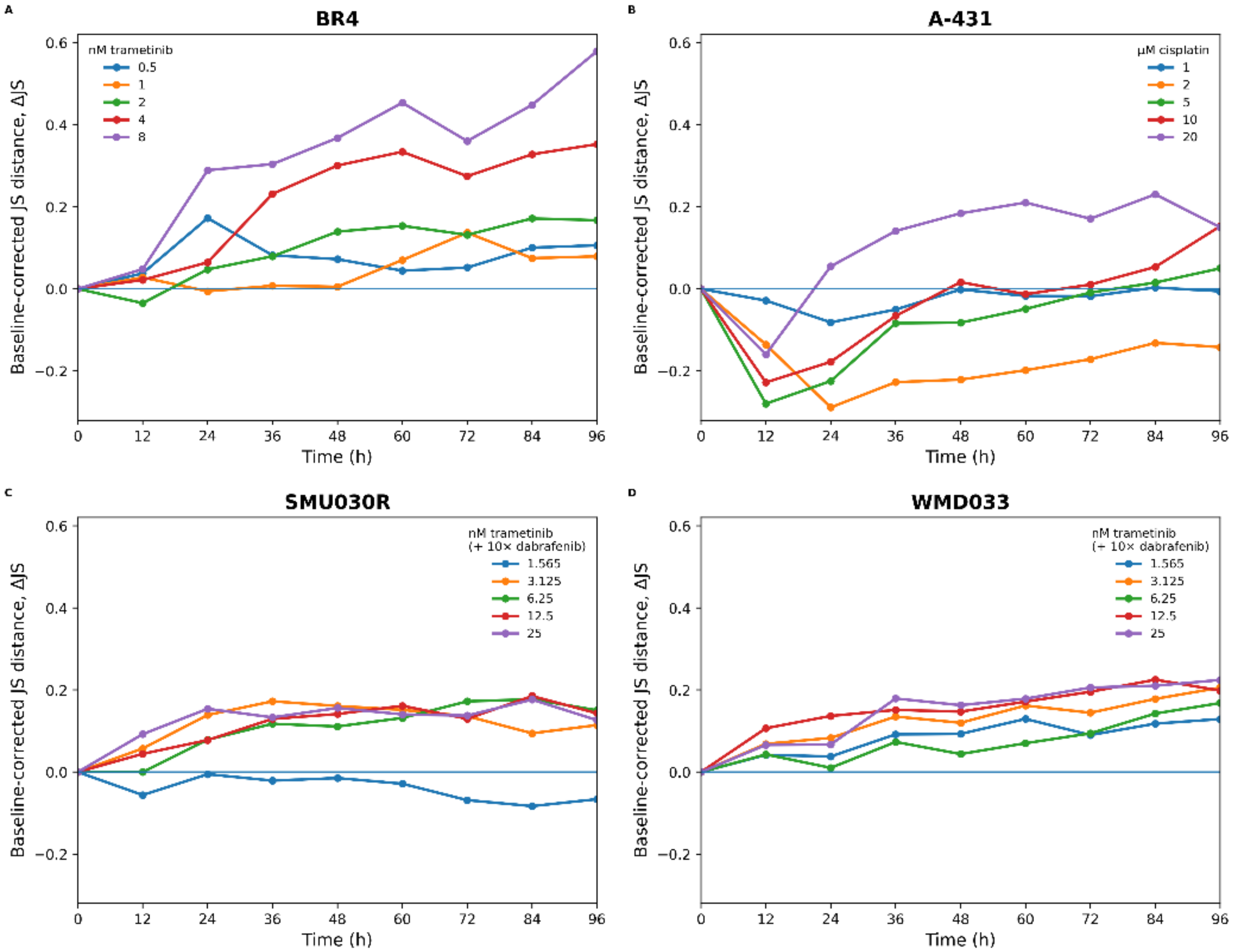


**Fig. S2.** Longitudinal population morphology divergence across all treatment doses. Baseline-corrected Jensen–Shannon distance ($\Delta JS$) was examined across all treated doses to summarise the overall magnitude of morphology-state redistribution over time. BR4 showed progressively greater divergence at higher trametinib concentrations, A-431 exhibited strong but temporally non-uniform separation, SMU030R showed smaller and more transient responses, and WMD033 displayed a more gradual longitudinal pattern. These aggregate trajectories complement the state-occupancy heatmaps by summarising overall population separation, whereas the state-level analysis identifies which morphology states contribute to that change.
